# Mechanistically distinct chromatinopathies converge on hypomethylated regulatory elements

**DOI:** 10.64898/2026.12.13.772483

**Authors:** Kenan Sevinç

## Abstract

Chromatinopathies are neurodevelopmental syndromes caused by pathogenic variants in genes encoding proteins that write, erase or read chromatin marks or that remodel chromatin. DNA methylation episignatures have been developed to distinguish these syndromes. Whether patients with different chromatinopathies share methylation changes at classes of regulatory elements remains unclear. I reprocessed seven public cohorts from raw intensities through one pipeline, assembling 360,650 probes across 324 samples, and compared four syndromes with same-study controls. Convergence proved narrow and strictly one-directional: 242 probes were hypomethylated in at least three of four syndromes, including four probes that were hypomethylated in all four syndromes, while none was hypermethylated in three or more. Across 1,000 permutations, at most seven probes met the hypomethylation criterion in at least three syndromes. The signature was absent in idiopathic autism from the same cohort, yet partially present in 16p11.2 deletion, a non-chromatin copy-number disorder that also causes overgrowth. Convergent probes were enriched 2.94-fold in the poised promoter state of embryonic stem cells and depleted at active promoters, with no enrichment for the solo-WCGW sequence context associated with partially methylated domains. In an isogenic embryonic stem cell panel, mean methylation at these sites decreased with DNMT3A or NSD1 loss of function and increased with DNMT3A gain of function. In three additional chromatinopathies (ADNP syndrome, Kabuki syndrome and KMT2B-related dystonia), an adjustment-robust 45-probe core separated cases from controls in the predicted hypomethylated direction, while the permissive 242-probe set did not. Methylation in Kabuki syndrome and KMT2B-related dystonia was assessed by bisulfite sequencing. Both probe sets and genome-wide summary statistics are provided.

## Introduction

Variants in genes encoding chromatin-associated factors cause a large and growing class of neurodevelopmental syndromes [1]. Most of these disorders arise from de novo variants with dominant effects, suggesting that the genes involved are dosage-sensitive. These disorders cluster around a few macromolecular complexes. In cohorts ascertained for overgrowth with intellectual disability, chromatin-regulatory genes account for a substantial share of diagnoses [2], and the clinical pictures they produce overlap even when the underlying biochemistry does not: Sotos syndrome (NSD1), Weaver syndrome (EZH2), Tatton–Brown–Rahman syndrome (DNMT3A) and CHD8-related disorder share a recurring core of altered growth, macrocephaly and intellectual disability.

That overlap has been studied almost exclusively through episignatures, genome-wide methylation patterns in peripheral blood that distinguish individuals with each syndrome from controls and from individuals with other syndromes [3–5]. Episignatures have genuine clinical utility for diagnosis and variant reclassification, but they are constructed for discrimination. Feature selection rewards probes that separate syndromes; it does not ask whether the syndromes also share a state, and a classifier that performs well is compatible with either answer. The related question of whether mechanistically distinct chromatin disorders converge on common regulatory targets has therefore been addressed largely through indirect evidence, from pathway- or complex-level arguments, comparisons of a small number of methylomes [6], and observations that growth-disrupting chromatin variants perturb epigenetic age [7].

Model systems have begun to address the question more directly. An isogenic human embryonic stem cell panel carrying DNMT3A and NSD1 alleles showed convergent methylation abnormalities concentrated at enhancers and bivalent promoters [8], and multiplexed stem cell platforms have resolved functional subclasses among autism-risk genes that cut across gene families [9]. Both results argue that convergence is detectable when genetic background is held constant. Neither establishes that the same elements are affected in patient studies, where genetic backgrounds vary, blood serves as a proxy tissue and cohorts are small. Three obstacles have kept patient data from answering this. First, published beta matrices come from different normalisation pipelines, so probe-level effects are not directly comparable across studies. Second, blood cell composition differs between syndrome groups and can generate an apparently shared signal. Third, and most consequential for interpretation, a shared feature found only among chromatin disorders means something different from one shared with non-chromatin disorders of the same phenotype - a comparison that requires non-chromatin groups profiled in the same cohort.

Here I reprocess seven public cohorts from raw intensities through one pipeline, estimate and adjust for cell composition and sex, and ask which probes move in the same direction across four chromatin disorders analysed against controls from their own study. then characterise the sequence context of the convergent sites, their chromatin state in embryonic stem cells, their response to DNMT3A dosage in an isogenic panel and their accessibility in CHD8-haploinsufficient neurons. I then test the resulting probe sets in three further chromatinopathies that took no part in defining them.

## Methods

### Cohort selection and data sources

I searched the Gene Expression Omnibus for human DNA-methylation studies of monogenic chromatin disorders. Series providing raw IDAT files together with a usable group annotation were assigned to the discovery analysis; series that provided only processed methylation values or used a non-array platform were held back for validation (Supplementary Table S1). Seven cohorts entered the discovery analysis: GSE74432 (Sotos/NSD1, Weaver/EZH2 and controls) [3], GSE113967 (CHD8 variants, idiopathic autism, 16p11.2 deletion and controls) [5], GSE116992 (Coffin–Siris/ARID1B and Nicolaides–Baraitser/SMARCA2) [4], GSE128801 (DNMT3A p.Arg771Gln and wild-type) [7], GSE120428 (DNMT3A loss- and gain-of-function) [10], GSE167230 (Tatton–Brown–Rahman and related disorders) [6] and GSE191276 (Sotos) [11]. The assembled resource comprises 324 samples profiled on the Illumina 450K or EPIC platform (Supplementary Table S2).

### Raw data processing

All IDAT pairs were processed with one pipeline implemented in Python. Raw bead intensities were read with the IdatDataset reader in methylprep, and probes were mapped to addresses using the Illumina 450K (GPL13534) or EPIC (GPL21145) manifest, selected per sample from the number of bead types in the IDAT. Channel background was estimated per sample as the median out-of-band intensity (Type I green probes measured in the red channel and vice versa) and subtracted, with intensities floored at 1. Dye bias was corrected by scaling the red channel so that the mean in-band intensity of Type I red probes matched that of Type I green probes. Beta values were computed as M/(M + U + 100), with methylated and unmethylated signals assigned by design type: Type II probes from the green and red channels at address A, Type I probes from addresses B and A within the channel specified by the manifest.

### Probe filtering and harmonisation

The beta matrix for each cohort was restricted to the 454,181 probes shared by the 450K and EPIC manifests. Probes on the X and Y chromosomes and probes flagged in the manifest as overlapping a SNP (Probe_SNPs or Probe_SNPs_10) were removed, leaving **360**,**650 probes** for analysis across all 324 samples (missing values 0.045%). Probes reported elsewhere as cross-hybridising were not removed, because no such list is applied uniformly to both platforms in the source cohorts; the consequence is considered in the Discussion.

### Estimation of blood cell fractions

A reference was built from GSE35069, which profiles magnetically sorted leukocyte populations from six donors on the 450K array [15]. Cell-type centroids were computed for CD4+ T cells, CD8+ T cells, CD14+ monocytes, CD19+ B cells, CD56+ NK cells and granulocytes; the 50 most hypermethylated and the 50 most hypomethylated probes per cell type relative to the mean of the others were pooled into a discriminating probe set. Per-sample proportions were estimated by constrained projection in the sense of Houseman et al. [14], implemented as constrained least squares (scipy.optimize.lsq_linear, bounds [0, 1]) and normalised to sum to one. The procedure was validated on the six whole-blood samples of the reference study itself, recovering physiological proportions (granulocytes 56%, CD4+ 17%, CD8+ 7%, monocytes 8%, B cells 5%, NK cells 7%), and returned non-physiological fractions for fibroblasts, confirming that the reference is blood-specific (Supplementary Fig. S1). For the sensitivity analysis, the reference was extended to seven populations by replacing granulocytes with neutrophils and eosinophils.

### Sex inference

Sex was not reported for every cohort. For each sample I computed the fraction of X-chromosome probes with intermediate beta values (0.3 < β < 0.7), which is high in females because of X inactivation, and classified samples at a threshold of 0.25 (Supplementary Fig. S2). Inferred and reported sex agreed in 98.4% of the 129 samples with recorded sex. I used inferred sex as a covariate throughout.

### Differential methylation

Analyses were restricted to comparisons between cases and controls from the same cohort: NSD1 (38 cases vs 53 controls, whole blood, GSE74432), EZH2 (8 vs 53, GSE74432), CHD8 pathogenic variants (7 vs 48, GSE113967) and DNMT3A (4 vs 7, GSE128801). Beta values were logit-transformed to M-values and modelled by ordinary least squares as M ~ group + five cell-type proportions + sex, with two-sided t-tests on the group coefficient. Because the six estimated proportions sum to one, granulocytes were omitted as the reference category and the remaining five entered the model; in the seven-population sensitivity model, eosinophils were omitted for the same reason. Effect sizes (Δβ) are reported on the beta scale as the difference between group means (cases minus controls).

No sample was excluded on quality grounds. Where the number of samples in a contrast is smaller than the number of that genotype in the cohort inventory (Supplementary Table S2), the difference reflects the restriction to whole-blood samples: GSE74432 profiles fibroblasts as well as whole blood, and the whole-blood restriction reduces its 41 NSD1 cases and 57 controls to the 38 and 53 analysed here.

ARID1B/Coffin–Siris and SMARCA2/Nicolaides–Baraitser were not analysed as primary contrasts because GSE116992 contains no controls. Comparing ARID1B cases with external controls yielded 65,898 probes, an implausible count that reflects cross-cohort batch rather than biology. The independent Sotos replication cohort (GSE191276, 3 vs 4) returned no significant probes and is reported as underpowered.

### Definition of convergence and permutation null

A probe was called convergent when, in at least three of the four syndromes, it met both thresholds (p < 0.01 and |Δβ| > 0.05) and showed the same direction of effect. The null was estimated by permuting group labels 1,000 times and re-running the full procedure, including the adjustment model. Because the Sotos and Weaver contrasts share the same GSE74432 controls, labels were shuffled jointly among all samples in each study that entered a primary contrast (in GSE74432, Sotos, Weaver and control samples together), which preserves the correlation that shared controls induce between contrasts; covariates stayed with their samples (Supplementary Table S3).

Convergent probes are not independent observations: they cluster into genomic regions, so probe-level tests against a background of all analysed probes treat correlated positions as separate evidence. The two tests that compare the convergent set with a background (direction concordance in the isogenic hESC panel and overlap with neuronal ATAC-seq peaks) were therefore repeated at the locus level with a block-resampling null. Convergent probes within 1 kb on the same chromosome were merged into loci, giving 213 loci from the 242 probes (186 loci contained a single probe and the largest contained three probes). The statistic was recomputed as the mean across loci, and the null was built from 10,000 draws in which each locus was replaced by an equally sized run of consecutive probes starting at a random position on the same chromosome, so that block size and local probe spacing are preserved. Empirical p-values are reported with the resolution limit of 10,000 draws (1 × 10^−4^) (Supplementary Table S4).

### Region merging and annotation

Convergent probes were merged into regions when consecutive probes on the same chromosome lay within 1 kb; regions containing at least two probes are reported. Gene assignments come from the manifest UCSC_RefGene_Name field.

### Replicative-history index and sensitivity analyses

Solo-WCGW probes (CpGs flanked by A or T on both sides with no other CpG within 35 bp), the sequence context that erodes in partially methylated domains with cell division [16] were identified from the manifest Forward_Sequence field (22,129 probes in the filtered set). The mean beta across these probes was used as a per-sample index of replicative history. Three nested models were compared: (A) five mature cell types + sex; (B) seven cell types including neutrophils and eosinophils + sex; (C) model B plus the solo-WCGW index.

### Chromatin-state and sequence-context annotation

Probes were annotated with the ENCODE/Broad 15-state ChromHMM segmentation of H1 human embryonic stem cells [17] (hg19, UCSC wgEncodeBroadHmmH1hescHMM).

Enrichment is expressed as the ratio of the proportion of convergent probes in a state to the proportion of all 360,650 analysed probes in that state. Manifest Enhancer and DHS flags were used in the same way.

### Comparison with an isogenic hESC series

All 17 IDAT pairs from GSE299394 [8] (four wild-type H1 clones and clones carrying DNMT3A frameshift (n = 3), DNMT3A p.Arg882His (n = 2), DNMT3A gain-of-function (n = 4) or NSD1 frameshift (n = 4) alleles) were processed with the identical pipeline. Per-genotype Δβ was computed against the mean of the wild-type clones, and the distribution of Δβ at convergent probes was compared with the distribution of Δβ across all analysed probes by two-sided Mann–Whitney tests.

### Chromatin accessibility

I used filtered ATAC-seq peak calls (hg19) from GSE236992 [18]. The dataset included two isogenic CHD8+/− hESC clones, each profiled in duplicate, and two wild-type replicates. All samples were differentiated into NGN2-induced neurons. A peak was called present for a genotype when it was detected in at least two samples of that genotype, and probe-level overlap was tested by Fisher’s exact test against all analysed probes.

### Independent validation cohorts

I used two independent cohorts to evaluate the probe sets. Neither provided raw array data for the discovery analysis.

GSE152427 [12] profiles peripheral blood of 24 individuals with ADNP syndrome and 33 controls on the EPIC array. The archive contains no IDAT files, so beta values were computed from the deposited methylated and unmethylated signal intensities as M/(M + U + 100), without the background and dye-bias corrections applied to the discovery cohorts. Cell-type proportions were estimated with the same reference and procedure as above; they did not differ between groups (granulocytes 47.9% in probands against 48.0% in controls).

GSE199836 [13] profiles peripheral blood of 10 individuals with KMT2B-related childhood-onset dystonia, 10 with Kabuki syndrome type 1 (KMT2D) and 29 controls by bisulfite sequencing. Per-CpG counts were taken from the deposited Bismark coverage files; their coordinates correspond to the hg19 manifest position of the interrogated cytosine plus one base, which I confirmed by comparing match rates at the three possible offsets (193 of 242 convergent positions at offset +1, compared with 20 at offset 0 and 8 at offset −1). Positions were retained when at least five reads were available in at least 80% of samples. This filter retained 169 of the 242 convergent positions and 31 of the 45 core positions, with a median depth of 39 reads.

Neither validation cohort can be compared with the discovery cohorts on absolute methylation, because both were processed by their depositors rather than through the pipeline used here, and in GSE199836 processing batch is perfectly confounded with group (cases and controls were run in disjoint batches). Validation therefore used a within-sample relative statistic. For each sample I computed the mean methylation of a probe set minus the mean methylation of a background set matched to it on control-group methylation level (the 200 nearest-ranked positions for each set member, with convergent positions excluded from the background) and compared cases with controls on this relative score using a two-sided Student’s t-test, with 95% confidence intervals from the same pooled variance. I used Fisher’s exact test to compare the proportions of hypomethylated positions in the probe set and the matched background. Because the relative score is the difference of two Δβ values, raw and background-subtracted effects can diverge where the genome-wide shift between groups is large: in KMT2B-related dystonia, mean Δβ for the matched background is +0.035, so the raw core-45 Δβ of +0.001 corresponds to a relative Δβ of −0.034. Supplementary Table S14 reports the raw Δβ, the set-level background Δβ and their difference for every position, so each headline value can be reconstructed.

### Benchmarking against the depositors’ processed data

The pipeline used here was written from scratch rather than built on an established package, so its output was compared with the processed beta matrix deposited by the authors of the largest discovery cohort (GSE74432), across the 326,549 probes and 122 samples the two matrices share. Agreement was quantified per sample and per probe by Pearson correlation and by the absolute difference in beta, and the NSD1 contrast was then re-run on the depositors’ matrix with the identical model and covariates, so that the effect of preprocessing on the reported result could be measured directly rather than inferred (Supplementary Table S5).

### Software

Analyses were run in Python 3.11 with NumPy, pandas, SciPy and methylprep 1.7.1 (IDAT parsing only); figures were produced with Matplotlib.

## Results

### A harmonised cross-chromatinopathy methylation resource

Reprocessing seven GEO cohorts from raw intensities through a single pipeline yielded a matrix of 360,650 probes across 324 samples spanning five chromatin disorders, two non-chromatin comparison groups and 121 controls (**Fig. 1a**, Supplementary Table S2). Because every cohort was normalised identically, between-cohort differences in preprocessing (a known obstacle to reusing published beta matrices) do not enter the comparison. The dominant axis of variation in the harmonised matrix remains the cohort of origin rather than disease group (Supplementary Fig. S3), which is why every contrast below is confined to a single study. Sex, missing from several cohorts, was inferred from X-chromosome methylation. Inferred and reported sex agreed in 98.4% of samples with recorded sex.

**Figure 1.**
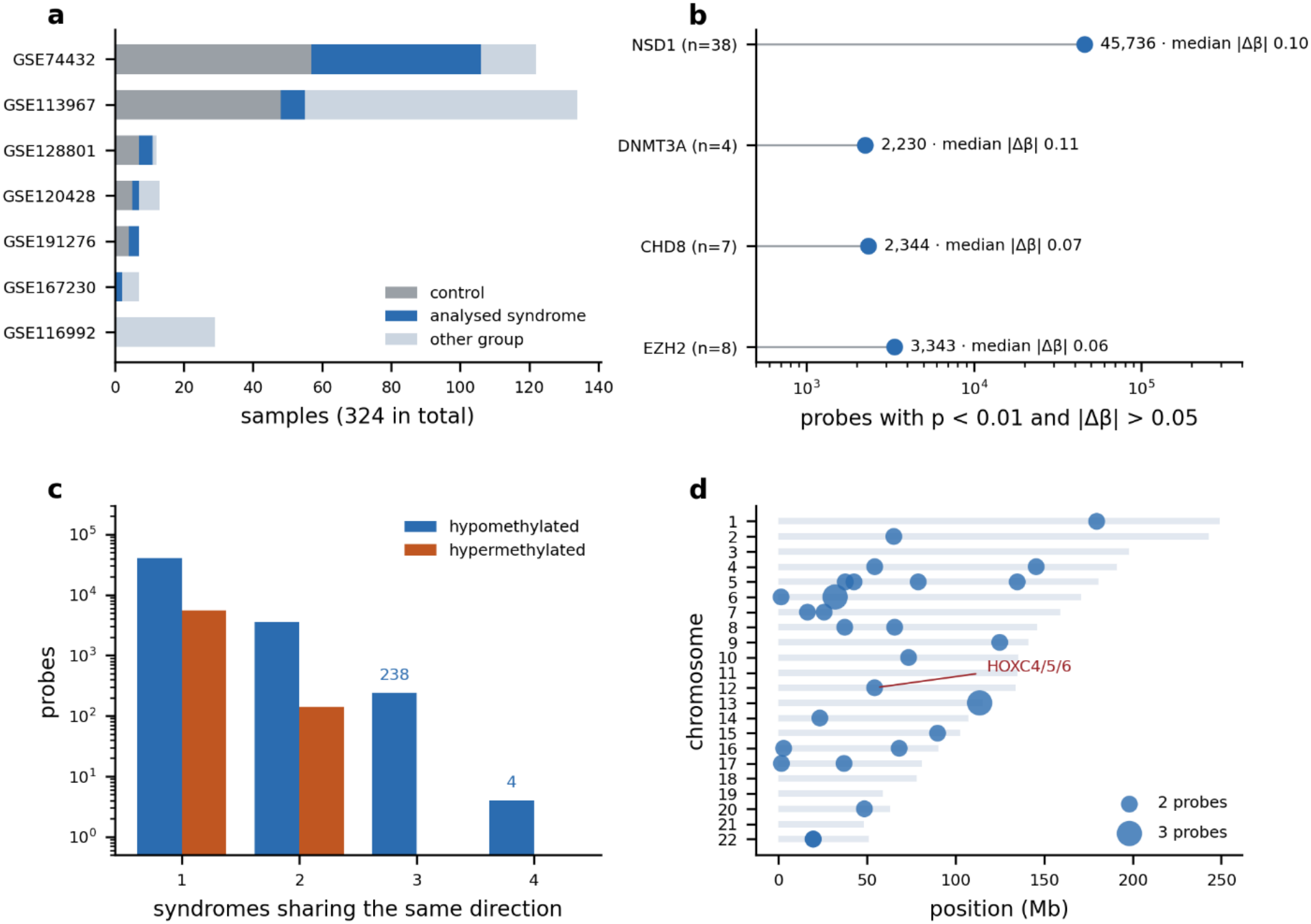
A harmonised reanalysis shows restricted, hypomethylation-only convergence. **(a)** Composition of the seven discovery cohorts: controls, the syndromes analysed in each cohort, and other groups present in the same series (324 samples). **(b)** Number of probes reaching p < 0.01 and |Δβ| > 0.05 in each within-cohort contrast, with the median |Δβ| of those probes; case numbers in parentheses. Note the logarithmic axis. **(c)** Number of probes shared by one, two, three or four syndromes, separately for the hypomethylated and hypermethylated directions. No probe is shared by three or more syndromes in the hypermethylated direction; Across 1,000 label permutations, at most seven probes met the hypomethylation criterion in at least three syndromes. No probe met it in all four. **(d)** Genomic positions of the 27 multi-probe convergent regions; point size shows the number of probes in the region (two or three), and the HOXC4/HOXC5/HOXC6 cluster is labelled.

Because the pipeline was written from scratch, its output was checked against the processed matrix deposited by the authors of the largest cohort (GSE74432). Across the 326,549 probes and 122 samples they share, per-sample correlation has a median of 0.998 and the median absolute difference in beta is 0.036, the offset expected from different background and dye-bias handling. What matters is the contrast rather than the absolute value: re-running the NSD1 comparison on the depositors’ matrix with the identical model returns Δβ correlated at r = 0.991 with the values reported here. Of the probes that were significant in this analysis, 87.0% were also significant in the depositors’ matrix. All 227 of the 242 convergent probes present in that matrix move in the same direction (mean Δβ −0.214 against −0.239). The convergent set is not an artefact of this preprocessing.

### Per-syndrome signal spans an order of magnitude

Within-cohort contrasts recovered the expected hierarchy of effect sizes (**Fig. 1b**). The NSD1 (Sotos syndrome) contrast yielded 45,736 probes at p < 0.01 and |Δβ| > 0.05, of which 91.0% were hypomethylated. DNMT3A gave 2,230 probes (97.3% hypomethylated), CHD8 2,344 (88.3%) and EZH2 3,343 (59.6%). Control-versus-control contrasts, with both arms drawn at random from the controls of a single study, returned 72–281 probes at the same thresholds (Supplementary Fig. S4), 8- to 635-fold below the observed counts; the per-contrast threshold is therefore permissive, and it is the conjunction across syndromes that is stringent. With seven or eight cases, the estimated detection threshold for |Δβ| ranged from 0.05 to 0.10, which is why the primary analysis rests on the direction of shared effects rather than on per-cohort significance.

### Convergence is restricted to hypomethylation

Of the 360,650 probes tested, 40,023 were hypomethylated in exactly one syndrome and 3,542 in two, but only 238 were shared by three of four syndromes and 4 by all four (**Fig. 1c**, Supplementary Table S6). The asymmetry between directions is complete: no probe was hypermethylated in three or more syndromes, against 5,534 and 141 hypermethylated in one and two syndromes, respectively. One thousand label permutations, each re-running the full adjustment model, produced a median of zero probes under either rule. In the hypomethylated direction, 974 of 1,000 permutations produced no probe shared by three or more syndromes, and the largest count, in a single permutation, was seven; in the hypermethylated direction the largest was four. No permutation produced a probe shared by all four syndromes. Compared with these null maxima, the observed counts of 242 and 4 probes give empirical p < 0.001 under both rules (Supplementary Table S3), so the observed sharing is far above chance even though its absolute size is modest. The four probes shared by every syndrome lie at *LMO4, FAM163A, LHX6* and *NUAK1*. The 242 convergent probes map to 213 loci, including 27 multi-probe regions (**Fig. 1d**, Supplementary Table S7), the largest of which span *MCF2L, PRRT1* and the *HOXC4*/*HOXC5*/*HOXC6* cluster.

### The signature is partially shared with 16p11.2 deletion and largely absent in idiopathic autism

GSE113967 contains, alongside CHD8 variant carriers, 52 individuals with idiopathic autism and 18 with 16p11.2 deletion profiled in the same study, which allows specificity to be tested with batch held constant (**Fig. 2**, Supplementary Table S8). In idiopathic autism, mean methylation at the convergent probes differed little between cases and controls: mean Δβ −0.004 and a single probe passing the significance and effect-size thresholds. CHD8 variants of uncertain significance behave the same way (mean Δβ −0.015, 2 probes). In 16p11.2 deletion, however, mean Δβ is −0.034, 83.9% of probes move in the hypomethylated direction and 50 of the 242 probes meet both thresholds. The convergent state is therefore not a generic neurodevelopmental or blood-derived artefact, but neither is it confined to disorders of chromatin regulators: a copy-number disorder that also causes macrocephaly and overgrowth carries a fraction of it. The signature may track the growth phenotype as much as the mechanism.

**Figure 2.**
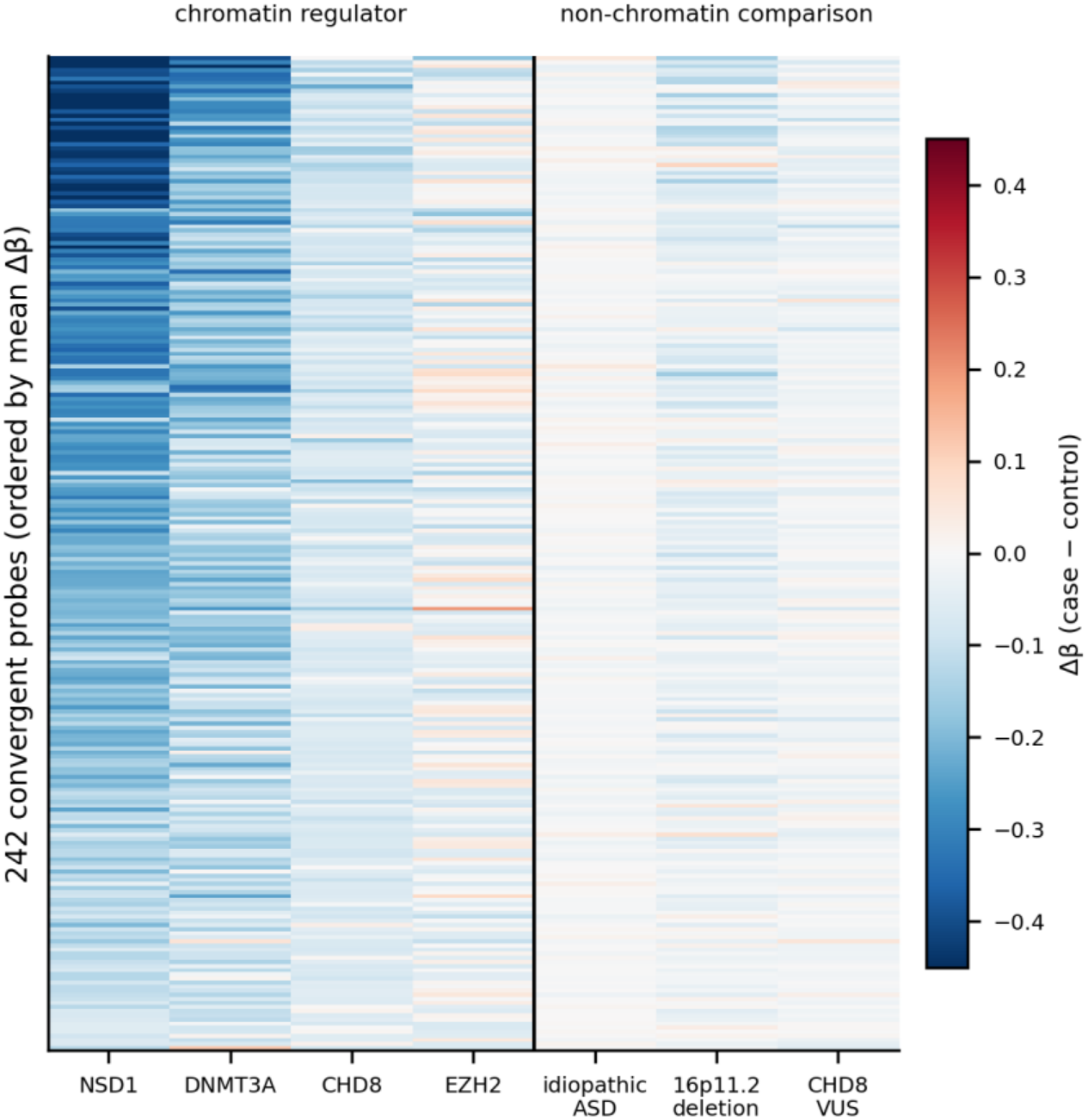
The convergent signature is absent in idiopathic autism and partial in 16p11.2 deletion. Δβ (case − control) at the 242 convergent probes, with rows ordered by mean Δβ across the four chromatin regulators. The four left-hand columns are the discovery syndromes; the three right-hand columns are groups profiled in GSE113967 alongside the CHD8 carriers (idiopathic autism, 16p11.2 deletion and CHD8 variants of uncertain significance). The colour scale is centred at zero.

### The set is robust to cell composition but attenuated by global hypomethylation

Blood composition differs between groups. In GSE74432, the mean estimated CD8+ fraction is 4.3% in controls, 1.6% in Sotos syndrome and 6.6% in Weaver syndrome. All models therefore include cell-type proportions. Extending the reference from five mature populations to seven, adding neutrophils and eosinophils, changed the convergent set from 242 to 256 probes but retained only 152 of the original ones (**Fig. 3a**, Supplementary Table S9). Adding the per-sample solo-WCGW index, a proxy for replicative history, reduced the set to 58 probes, of which 45 belong to the original 242. I report these 45 probes as an adjustment-robust core (Supplementary Table S10, Supplementary Fig. S5); three of the four probes shared by all syndromes (*LMO4, FAM163A, NUAK1*) are in it. This attenuation warrants cautious interpretation: the solo-WCGW index is itself lower in Sotos cases (−0.0146, p = 1 × 10^−6^), so global hypomethylation may be a consequence of NSD1 loss rather than an independent confounder, and adjusting for it risks removing part of the effect of interest.

**Figure 3.**
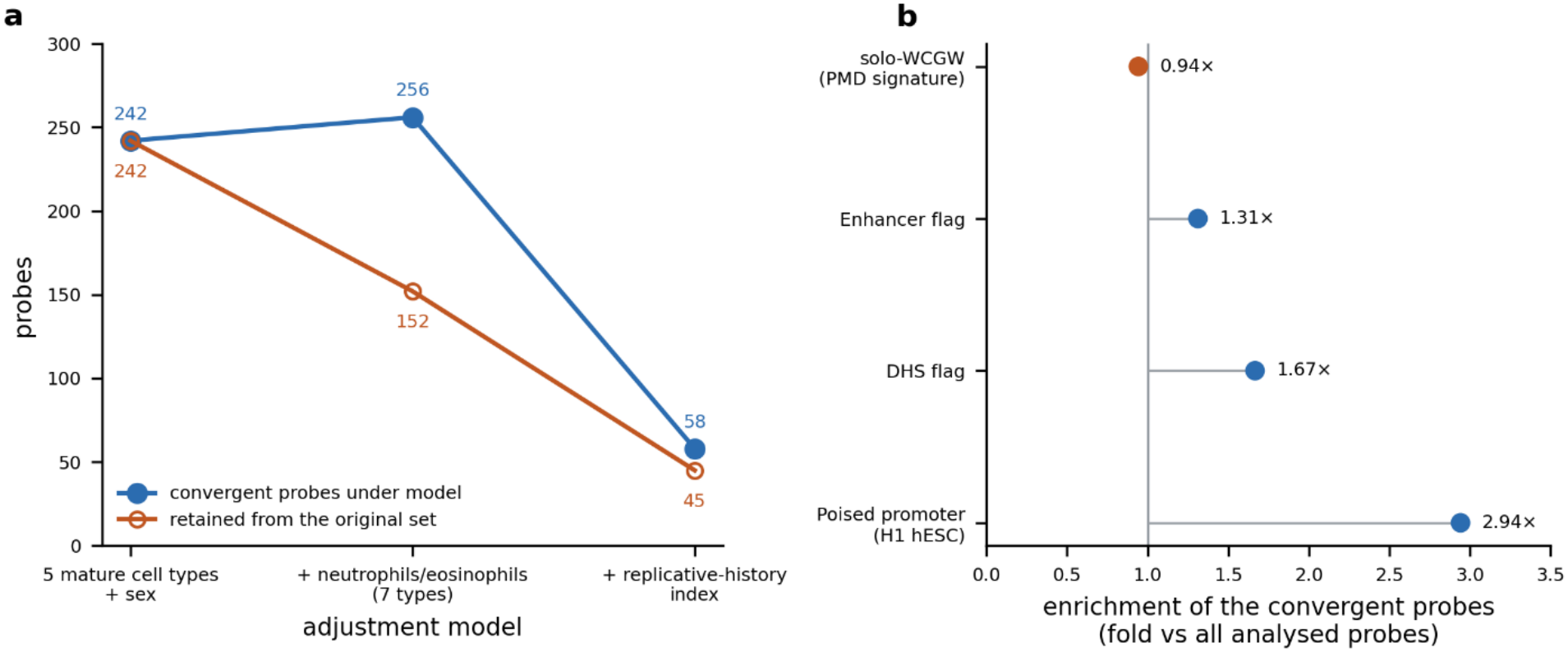
Sensitivity to adjustment and the regulatory context of the convergent set. **(a)** Size of the convergent set under three nested adjustment models (blue) and the number of probes retained from the original 242 (orange): five mature cell types plus sex; seven cell types including neutrophils and eosinophils; and the same model plus a per-sample solo-WCGW replicative-history index. The 45 original probes that remain convergent under the full model define the adjustment-robust core. **(b)** Enrichment of the 242 convergent probes relative to all 360,650 analysed probes in the solo-WCGW sequence context that marks partially methylated domains, in manifest enhancer and DNase-hypersensitive-site annotations, and in the poised promoter state of H1 embryonic stem cells. The vertical line marks no enrichment.

### Convergent sites are enriched at regulatory elements but show no enrichment for the solo-WCGW motif

The convergent probes are not enriched in the solo-WCGW sequence context that marks partially methylated domains (0.94-fold), arguing against a replicative-erosion explanation at the level of the sites themselves, while they are enriched at manifest enhancer (1.31-fold) and DNase-hypersensitive-site (1.67-fold) annotations (**Fig. 3b**). Mapping the probes onto the 15-state ChromHMM segmentation of H1 embryonic stem cells sharpens this: 38.4% of convergent probes and 13.1% of background probes map to poised (bivalent) promoters, a 2.94-fold enrichment, with further enrichment at strong (2.38-fold) and weak (2.01-fold) enhancers and depletion at active promoters (0.48-fold) (**Fig. 4a**, Supplementary Table S11). The 45-probe core shows a similar enrichment at poised promoters (2.72-fold). These state assignments describe embryonic stem cell chromatin, not the chromatin of the blood in which the methylation was measured; they identify the developmental element class to which the convergent positions belong, not their state in the assayed tissue.

**Figure 4.**
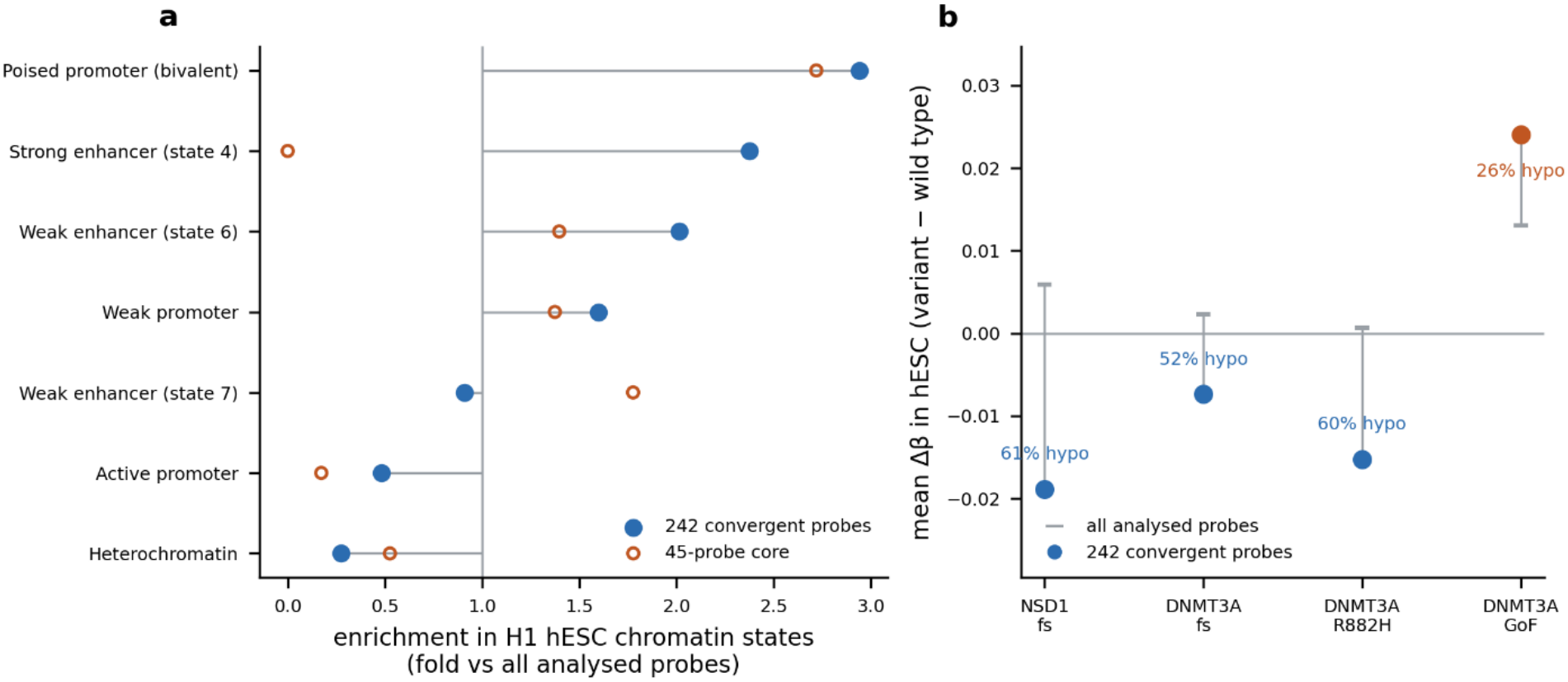
Convergent probes mark bivalent elements of embryonic stem cells and respond to DNMT3A dosage. **(a)** Enrichment of the 242 convergent probes (filled) and the 45-probe core (open) across ChromHMM states of H1 embryonic stem cells, relative to all analysed probes. States are those of the ENCODE/Broad 15-state segmentation; the assignment describes stem cell chromatin, not the blood in which methylation was measured. **(b)** Mean Δβ at the 242 convergent probes in each genotype of the isogenic H1 panel relative to wild-type clones (points), against the range for all analysed probes (grey). The percentage beside each point is the fraction of convergent probes moving in the hypomethylated direction. Mean methylation at these probes decreases in the loss-of-function groups and increases in the gain-of-function group.

### The same sites respond to DNMT3A dosage in an isogenic hESC series

If these elements are genuinely dosage-responsive, their methylation should move in an engineered system in the direction predicted by the allele. I tested this in GSE299394, an isogenic H1 panel carrying DNMT3A and NSD1 alleles (**Fig. 4b**, Supplementary Table S12). At the 242 convergent probes, mean Δβ relative to wild type is −0.0189 for NSD1 frameshift (61.2% in the hypomethylated direction against 36.4% of background probes, p = 1.5 × 10^−19^), −0.0153 for DNMT3A p.Arg882His (59.9% vs 48.7%, p = 4.7 × 10^−7^) and −0.0074 for DNMT3A frameshift (52.1% vs 44.0%, p = 1.5 × 10^−5^). In the gain-of-function clones, mean Δβ at the same probes shifts in the opposite direction, to +0.0240 with only 26.0% hypomethylated (p = 6.3 × 10^−5^). This directional double dissociation is difficult to explain by chance overlap, and it survives the non-independence of neighbouring probes: aggregating the 242 probes into 213 loci and comparing the observed statistic with 10,000 block-preserving draws gives an empirical p of 1 × 10^−4^ for every genotype, the resolution limit of that null.

Dosage responsiveness is a property of the permissive set, not of the core. At the locus level, the 45-probe core moves as predicted under NSD1 frameshift (p = 1 × 10^−4^) and DNMT3A p.Arg882His (p = 4 × 10^−4^), but not under DNMT3A frameshift (mean Δβ −0.002, p = 0.11) or in the gain-of-function clones (p = 0.23), where the full set does. The two sets therefore carry different evidence and are not interchangeable: the 242 probes demonstrate directional responsiveness to writer dosage, while the core is what survives adjustment and shows a consistent direction of effect in the three validation.

### disorderseproduces in unseen disorders

The effects in hESCs are an order of magnitude smaller than those in patient blood (0.01–0.03 against 0.07–0.24), so the result is a consistent shift in direction rather than a reproduction of the same signature.

### Convergent sites are depleted from accessible chromatin in the assayed induced-neuron model

I next asked whether the convergent sites are accessible in a neuronal model. Against ATAC-seq peaks from isogenic CHD8+/− and wild-type NGN2-induced neurons, convergent probes are depleted rather than enriched: 7.4% of the 242 convergent probes and 4.4% of the 45 core probes fall within a peak, against 16.3% of background probes (Fisher odds ratio 0.41, p = 7.6 × 10^−5^; and 0.24, p = 0.026; Supplementary Table S13). Because that test treats neighbouring probes as independent, it was repeated at the locus level: 8.5% of the 213 convergent loci contain a peak against a block-preserving null mean of 16.8% (empirical p = 3 × 10^−4^ over 10,000 draws), so the depletion is not an artefact of probe clustering. This is consistent with the chromatin-state assignment (elements that are poised in stem cells and inactive in induced neurons) and indicates that the convergent state is not read out as open chromatin at the stage profiled. A genotype comparison is not interpretable from these data: the wild-type samples yielded 12,260 and 16,898 peaks against 23,077–28,787 in the mutant samples, so presence or absence of a peak tracks peak-calling sensitivity rather than biology, and a signal-level analysis would require the aligned reads, which the submission does not provide.

### The adjustment-robust core replicates in three further chromatinopathies

The sets above were defined in four syndromes, so their generality has to be tested elsewhere. Three further chromatinopathies are available in cohorts that took no part in the definition and that could not enter the discovery analysis for technical reasons: ADNP syndrome on the EPIC array without raw IDAT files, and KMT2B-related childhood-onset dystonia and Kabuki syndrome assayed by bisulfite sequencing (**Fig. 5**, Supplementary Table S14). All three are growth-restricted rather than overgrowth disorders. The two cohorts do not carry equal weight. ADNP syndrome is an independent test on the same measurement platform as the discovery data, with cases and controls profiled together. The sequencing cohort is a stronger test of platform independence, because it reaches the same positions by a different chemistry, but a weaker test of group difference, because its processing batches coincide exactly with disease group; the background-matched statistic removes any genome-wide shift between batches but cannot exclude a locus-specific one. These results are reported as array validation and as orthogonal-platform validation, respectively, not as three equivalent replications.

**Figure 5.**
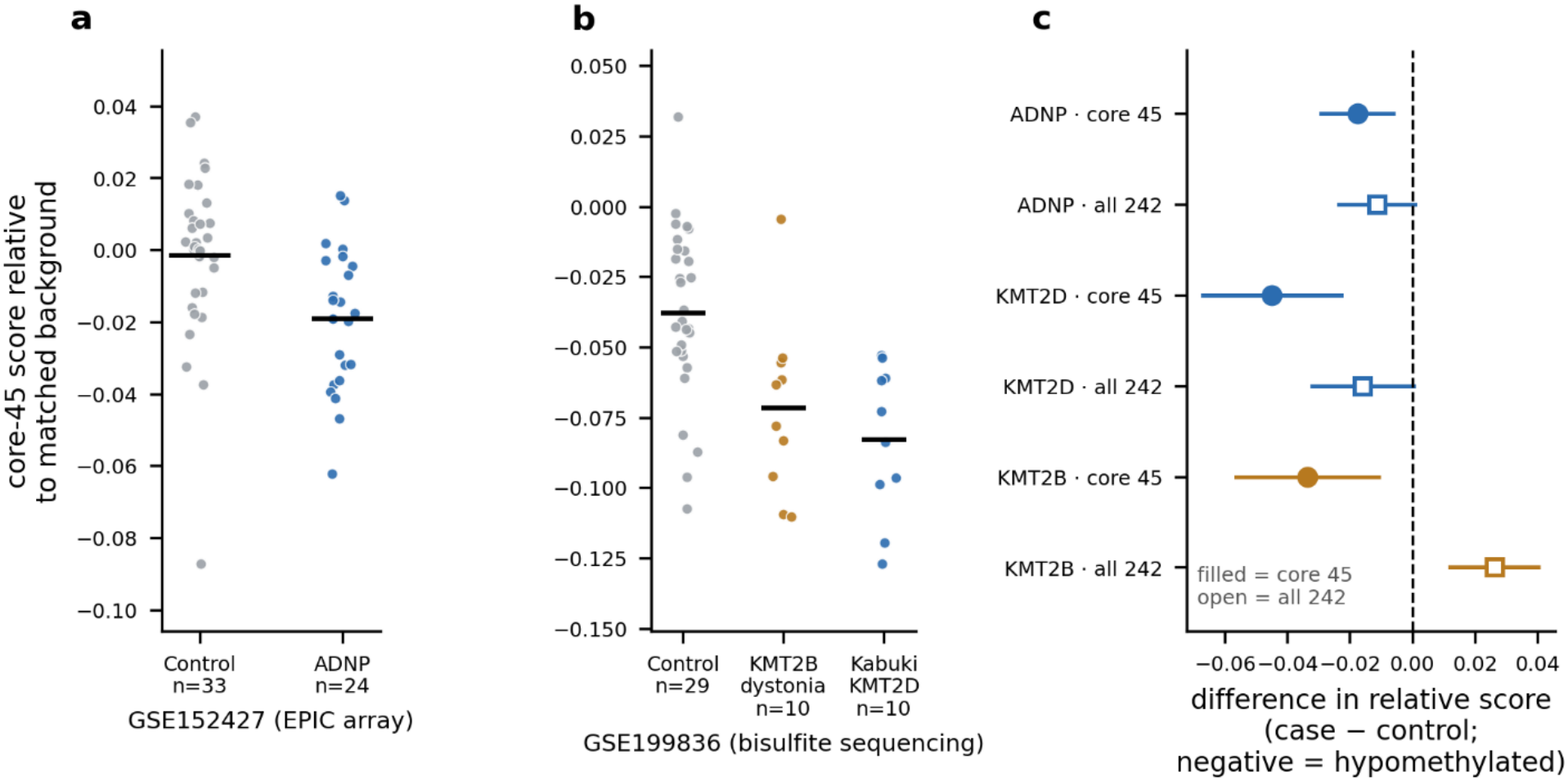
The adjustment-robust core replicates in three chromatinopathies that took no part in defining it. **(a)** Per-sample core-45 methylation score relative to a background set matched on control methylation level, in ADNP syndrome and controls profiled on the EPIC array (GSE152427). Horizontal bars are group means. **(b)** The same score in the bisulfite sequencing cohort (GSE199836): controls, KMT2B-related childhood-onset dystonia and Kabuki syndrome (KMT2D). Because processing batch is perfectly confounded with group in this cohort, only the background-relative score is interpretable. **(c)** Difference in relative score between cases and controls with 95% confidence intervals, for the 45-probe core (filled) and the full 242-probe set (open) in each of the three validation syndromes. Negative values indicate hypomethylation relative to matched background.

In ADNP syndrome the direction of the signature is reproduced: 57.4% of the 242 convergent probes move in the hypomethylated direction against 37.4% of positions matched on control methylation level (odds ratio 2.26, p = 4.6 × 10^−10^), and 27 of the 242 pass the discovery thresholds individually. The largest absolute effect was observed in the CDH23 region (Δβ −0.13). The magnitude, however, is an order of magnitude below the discovery syndromes: the absolute 242-probe score does not separate probands from controls once cell composition, sex and age are modelled (adjusted difference −0.0073, p = 0.35). On the background-relative score the core 45 separates the groups (−0.0175, 95% CI −0.0291 to −0.0060, p = 0.0035) while the full 242 does not (−0.0113, 95% CI −0.0235 to 0.0009, p = 0.068) (**Fig. 5a**).

The sequencing cohort gives the same ordering (**Fig. 5b, c**). In Kabuki syndrome the core 45 separates cases from controls in the predicted direction (−0.0449, 95% CI −0.0670 to −0.0228, p = 2.0 × 10^−4^) and the full 242 falls short of significance (−0.0159, p = 0.056). In KMT2B-related dystonia the core 45 again separates the groups in the predicted direction (−0.0337, 95% CI −0.0565 to −0.0108, p = 0.005), but the full 242 moves the opposite way (+0.0263, p = 5.8 × 10^−4^). Across the three disorders in the two validation cohorts, therefore, the adjustment-robust core behaves as predicted and the permissive set does not. This ordering was not used in constructing either set, since the core was defined by adjustment stability within the discovery cohorts alone. It is also the opposite of the ordering seen in the isogenic panel, where the full set responds to dosage in all four genotypes and the core in two. The two sets are complementary rather than nested in strength: the 242 probes index dosage responsiveness, whereas the core indexes reproducibility across adjustment models and across disorders.

## Discussion

Reprocessing seven public cohorts through one pipeline shows that mechanistically distinct chromatinopathies do converge on a shared methylation state in peripheral blood, but that the state involves a small set of consistently hypomethylated sites at elements that are poised rather than active in embryonic stem cells. Four probes are shared by all four discovery syndromes and 242 by at least three; none is shared in the hypermethylated direction. The same probes respond to DNMT3A dosage in an isogenic embryonic stem cell panel in the direction the allele predicts, and a 45-probe subset that is shared by the primary and most extensively adjusted models reproduces in three chromatinopathies that played no part in defining it.

The size of the convergent set invites the objection that 242 probes out of 360,650 is a trivial overlap. Three observations argue otherwise. One thousand label permutations produced at most seven probes under the three-syndrome rule, none at all in 974 of them, and never a probe shared by all four syndromes, so the overlap expected by chance is far below the 242 observed. The rule is also deliberately conservative: a probe must independently clear p < 0.01 and |Δβ| > 0.05 in three separate contrasts, two of which have seven and eight cases. With that power asymmetry, the count is a lower bound set by the weakest cohorts rather than an estimate of the true shared set. Finally, the convergent probes behave as a coherent group in assays that played no part in selecting them.

The directional asymmetry is the most striking feature and the least expected. Hypomethylation dominates every individual contrast as well, but single-syndrome analyses still yield thousands of hypermethylated probes, and these simply fail to align across syndromes. Reduced dosage of a DNA methyltransferase produces hypomethylation trivially; that the same direction is shared by a remodeller (CHD8) and a Polycomb component (EZH2) is not trivial, and fits destabilisation of elements whose methylation state requires continuous re-establishment better than loss of one enzymatic activity.

The validation cohorts settle two questions that the discovery analysis left open and raise a third. The first is circularity. The 242 probes and the 45-probe core were both defined in the same four syndromes, so their behaviour there is not evidence of generality; their behaviour in ADNP syndrome, Kabuki syndrome and KMT2B-related dystonia is. The second is the choice between the two sets. Within the discovery cohorts there was no principled way to prefer the permissive 242 over the adjustment-robust core, and I reported both because adjusting for a replicative-history index that is itself altered in Sotos may remove real signal. The validation breaks that tie in favour of the core, which moves in the predicted direction in all three validation disorders, while the permissive set is marginal in two and inverted in the third. That preference is specific to reproducibility across disorders and adjustment layers; in the isogenic panel the ordering reverses, and the full set is the one that tracks writer dosage across all four variant groups. The third question is raised rather than settled: the amplitude of the shared state in these three disorders is roughly an order of magnitude below that in the overgrowth syndromes, so the elements are shared but the degree to which they are disturbed is not.

That amplitude gradient bears directly on the 16p11.2 result, which constrains interpretation more than any of the positive findings. GSE113967 permits a within-cohort comparison of idiopathic autism, 16p11.2 deletion and CHD8 variants. Autism shows nothing, while 16p11.2 deletion carries a fifth of the signature in the same direction. 16p11.2 deletion involves no chromatin-regulatory gene of the kind studied here, but it causes macrocephaly and overgrowth and is the deletion half of a mirror dosage phenotype [19]. Taken alone, the parsimonious reading was that the convergent state tracks the growth phenotype rather than membership of the chromatin machinery. The validation cohorts argue against the strong form of that reading, because the three disorders are associated with growth restriction and all three show the core moving in the predicted direction. A working model that accommodates both observations is that membership of the chromatin machinery determines which elements are affected, while the amplitude of the disturbance covaries with the growth phenotype. This is a hypothesis generated by the data rather than a demonstrated relationship: the syndromes are grouped by diagnosis, not scored for growth, and no quantitative association between severity and methylation change has been tested. Such a test would require harmonised growth measurements these archived datasets do not carry.

What the convergent sites are is more consistent across assays than what they mean. They are not enriched in the solo-WCGW context that marks partially methylated domains, so they are not the residue of replicative erosion at the level of the sites themselves [16]; they are enriched at DNase-hypersensitive sites and enhancer annotations; they are strongly enriched in the poised promoter state of H1 embryonic stem cells and depleted at active promoters [17]; and they are depleted in the accessible compartment of induced neurons [18]. Together these place the convergent state at developmentally dynamic elements held poised early and closed at the neuronal stage profiled, the element class nominated independently by isogenic stem cell work [8]. The chromatin-state assignment is made in embryonic stem cells and not in blood, and should be read as identifying a developmental element class rather than the state of those elements in the assayed tissue. The directional double dissociation in the isogenic panel, where loss- and gain-of-function alleles move the same probes in opposite directions, is the strongest available evidence that these elements track writer dosage rather than an unrelated correlate. It remains an association: nothing here manipulates an element and measures the consequence.

Two caveats shape how far the result travels. The first is adjustment ambiguity. Adding a global replicative-history index reduces the convergent set from 242 to 58 probes, but that index is itself lower in Sotos cases, so it may be a consequence of NSD1 loss rather than an independent confounder. I therefore reported both sets and let the independent cohorts arbitrate. The second is tissue. The patient analyses used peripheral blood, a tissue developmentally distant from the neural lineage in which these disorders originate, and the accessibility data show the convergent elements are not open in neurons at the stage profiled. Blood is best read as a bridge rather than an endpoint: it establishes that mechanistically distinct chromatin variants leave a shared, directionally coherent mark on developmentally dynamic elements, and it localises that mark to a class of elements that can now be tested where the disorders act. Settling causality would require perturbing a convergent element in neural cells of several genotypes and asking whether the disease-associated state shifts, which needs isogenic human neural models of the kind now available for ARID1B [20] and PTEN [21] rather than archived blood.

Further limitations are worth stating plainly. The discovery cohorts are small and unevenly powered, so the convergent set is defined by the strongest contrasts and tested by the weakest. Chronological age is unavailable for most discovery samples and could not be modelled, and the deconvolution reference derives from adult donors while many patients are paediatric. Probes reported as cross-hybridising were not filtered out; a mis-mapping probe would have to clear the thresholds in three separate contrasts to enter the convergent set, which makes a systematic contribution unlikely, but individual positions should be confirmed before being pursued. The validation cohorts carry their own limits: neither could be reprocessed from raw data, so both were analysed with a relative rather than an absolute statistic, and in the sequencing cohort processing batch is perfectly confounded with group, which is why only the background-matched comparison is reported there. Coffin–Siris and Nicolaides–Baraitser cohorts lack in-cohort controls, and no public patient methylation data exist for SETD2, HIST1H1E or PTEN in this context, so the discovery panel comprises four syndromes rather than the seven the clinical literature would suggest. The accessibility comparison between CHD8 genotypes could not be performed because peak numbers differ about two-fold between genotypes in the available peak calls.

Within these limits, the results support a restricted, directionally coherent methylation state shared across several chromatinopathies, enriched at elements annotated as poised in embryonic stem cells. A permissive probe set responds to writer perturbation in an isogenic system, while an adjustment-robust subset shows cross-disorder support in independent cohorts. Its relationship to growth, neural development and disease mechanism remains to be established.

## Data and code availability

All primary data are public. Discovery cohorts: GSE74432, GSE113967, GSE116992, GSE128801, GSE120428, GSE167230 and GSE191276. Validation cohorts: GSE152427 (ADNP syndrome, EPIC array) and GSE199836 (KMT2B- and KMT2D-related disorders, bisulfite sequencing). Supporting datasets: GSE35069 (sorted-leukocyte deconvolution reference), GSE299394 (isogenic hESC methylation) and GSE236992 (ATAC-seq of CHD8+/− induced neurons). No new primary data were generated for this study and no new human samples were collected.

Every derived result reported here is provided with the manuscript as Supplementary Tables S1– S15: the convergent probe list, the convergent regions, the adjustment-robust 45-probe core, the specificity and adjustment-sensitivity analyses, the chromatin-state enrichments, the isogenic hESC direction concordance, the ATAC-seq overlap, the per-position validation statistics, and per-syndrome summary statistics for all 360,650 probes in every contrast. The full result set can therefore be reused without re-running the analysis.

The analysis pipeline and the harmonised beta matrix are available from the author on reasonable request. The pipeline regenerates it from the public raw data; the Methods describe every processing step needed to do so.

## Acknowledgements

During the preparation of this work, I used Claude Opus 5 (Anthropic) to identify relevant public datasets and cohorts, to write and execute code for the re-analysis of publicly available data, and to draft and edit the manuscript. ChatGPT 6.1 Sol (OpenAI) was used to review the analysis. I independently re-ran the complete pipeline from minimally processed data to figures, reviewed and revised all AI-generated code and text, and take full responsibility for the content of this publication.

## References

1. Fahrner JA, Bjornsson HT. Mendelian disorders of the epigenetic machinery: tipping the balance of chromatin states. Annu Rev Genomics Hum Genet 2014;15:269–93. PMID 25184531.

2. Tatton-Brown K, et al. Mutations in epigenetic regulation genes are a major cause of overgrowth with intellectual disability. Am J Hum Genet 2017;100:725–736. PMID 28475857.

3. Choufani S, et al. NSD1 mutations generate a genome-wide DNA methylation signature. Nat Commun 2015;6:10207. PMID 26690673.

4. Aref-Eshghi E, et al. BAFopathies’ DNA methylation epi-signatures demonstrate diagnostic utility and functional continuum of Coffin-Siris and Nicolaides-Baraitser syndromes. Nat Commun 2018;9:4885. PMID 30459321.

5. Siu MT, et al. Functional DNA methylation signatures for autism spectrum disorder genomic risk loci: 16p11.2 deletions and CHD8 variants. Clin Epigenetics 2019;11:103. PMID 31311581.

6. Velasco G, et al. Interplay between histone and DNA methylation seen through comparative methylomes in rare Mendelian disorders. Int J Mol Sci 2021;22:4568. PMID 33916664.

7. Jeffries AR, et al. Growth disrupting mutations in epigenetic regulatory molecules are associated with abnormalities of epigenetic aging. Genome Res 2019;29:1057–1066. PMID 31160375.

8. Wheeler MES, et al. Convergent DNA methylation abnormalities at enhancers and bivalent promoters in human growth disorders. Epigenetics Chromatin 2025;19:8. PMID 41456056.

9. Cederquist GY, et al. A multiplex human pluripotent stem cell platform defines molecular and functional subclasses of autism-related genes. Cell Stem Cell 2020;27:35–49.e6. PMID 32619517.

10. Heyn P, et al. Gain-of-function DNMT3A mutations cause microcephalic dwarfism and hypermethylation of Polycomb-regulated regions. Nat Genet 2019;51:96–105. PMID 30478443.

11. Brennan K, et al. NSD1 mutations deregulate transcription and DNA methylation of bivalent developmental genes in Sotos syndrome. Hum Mol Genet 2022;31:2164–2184. PMID 35094088.

12. Breen MS, et al. Episignatures stratifying Helsmoortel-Van Der Aa syndrome show modest correlation with phenotype. Am J Hum Genet 2020;107:555–563. PMID 32758449.

13. Lee S, et al. Comparison of methylation episignatures in KMT2B- and KMT2D-related human disorders. Epigenomics 2022;14:537–547. PMID 35506254.

14. Houseman EA, et al. DNA methylation arrays as surrogate measures of cell mixture distribution. BMC Bioinformatics 2012;13:86. PMID 22568884.

15. Reinius LE, et al. Differential DNA methylation in purified human blood cells: implications for cell lineage and studies on disease susceptibility. PLoS One 2012;7:e41361. PMID 22848472.

16. Zhou W, et al. DNA methylation loss in late-replicating domains is linked to mitotic cell division. Nat Genet 2018;50:591–602. PMID 29610480.

17. Ernst J, et al. Mapping and analysis of chromatin state dynamics in nine human cell types.Nature 2011;473:43–9. PMID 21441907.

18. Shi X, et al. Heterozygous deletion of the autism-associated gene CHD8 impairs synaptic function through widespread changes in gene expression and chromatin compaction. Am J Hum Genet 2023;110:1750–1768. PMID 37802044.

19. Jacquemont S, et al. Mirror extreme BMI phenotypes associated with gene dosage at the chromosome 16p11.2 locus. Nature 2011;478:97–102. PMID 21881559.

20. Martins-Costa C, et al. ARID1B controls transcriptional programs of axon projection in an organoid model of the human corpus callosum. Cell Stem Cell 2024;31:866–885.e14. PMID 38718796.

21. Fu S, et al. Autism-specific PTEN p.Ile135Leu variant and an autism genetic background combine to dysregulate cortical neurogenesis. Am J Hum Genet 2023;110:826–845. PMID 37098352.

