## Supplementary figures for "Mechanistically distinct chromatinopathies converge on hypomethylated regulatory elements"

### Supplementary tables

S1 Datasets screened, their role in the study, and the reason each was assigned to discovery or validation.

S2 Sample inventory with inferred sex and cell-type fractions (324 samples).

S3 Permutation null: convergent probe counts under 1,000 label permutations.

S4 Locus-level block-resampling tests of the chromatin-accessibility overlap and the isogenic hESC direction concordance.

S5 Agreement between this pipeline and the depositors' processed matrix for GSE74432.

S6 The 242 convergent probes with per-syndrome effect sizes, p-values, sharing and discordance flags.

S7 The 27 convergent regions.

S8 Specificity of the convergent signature across chromatin and non-chromatin groups.

S9 Sensitivity of the convergent set to adjustment layers.

S10 The adjustment-robust 45-probe core.

S11 Chromatin-state enrichment in H1 hESC (all 15 states).

S12 Direction concordance in the isogenic hESC panel.

S13 Overlap with ATAC-seq peaks of CHD8+/- and wild-type induced neurons.

S14 Per-position validation statistics in ADNP syndrome, KMT2B-related dystonia and Kabuki syndrome: raw $\Delta\beta$, the matched-background $\Delta\beta$ of the corresponding probe set, and the background-relative $\Delta\beta$.

S15 Full summary statistics for all 360,650 probes in every contrast (gzip-compressed).

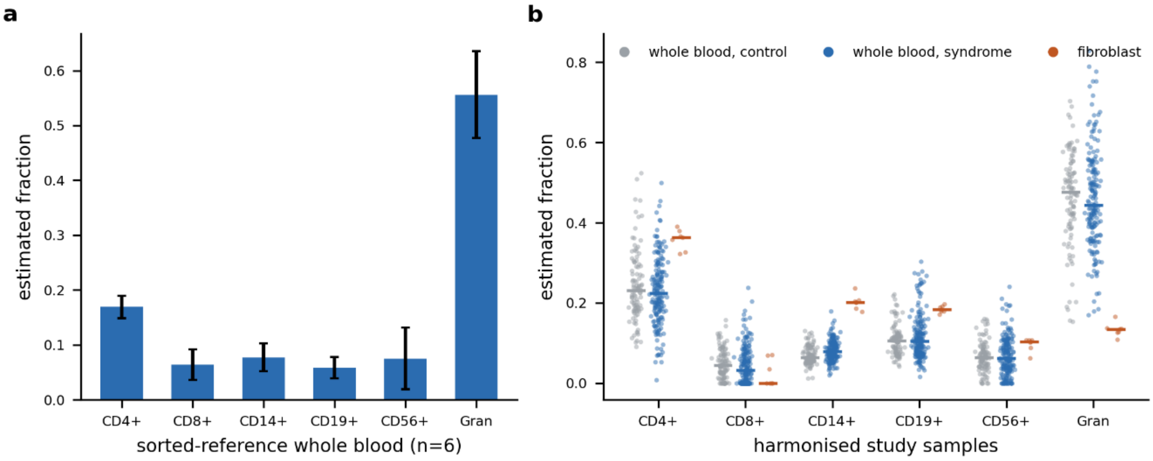


S1 Deconvolution validation on the reference whole-blood samples and on fibroblasts.

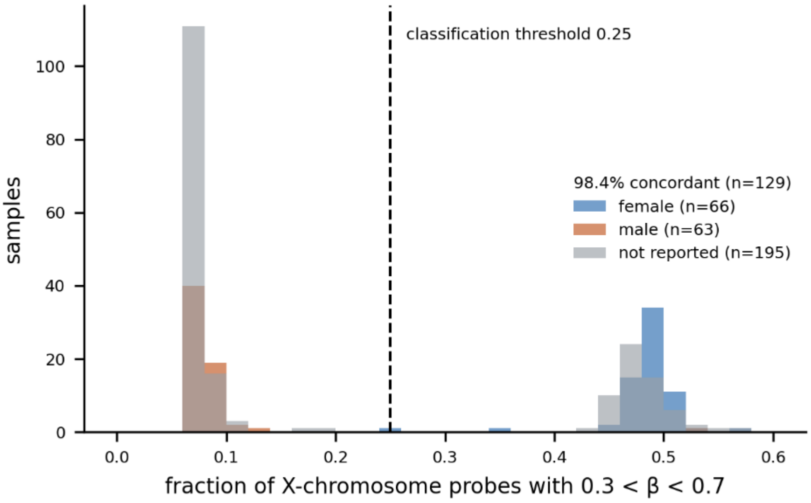


S2 Distribution of the X-chromosome intermediate-beta fraction used for sex inference.

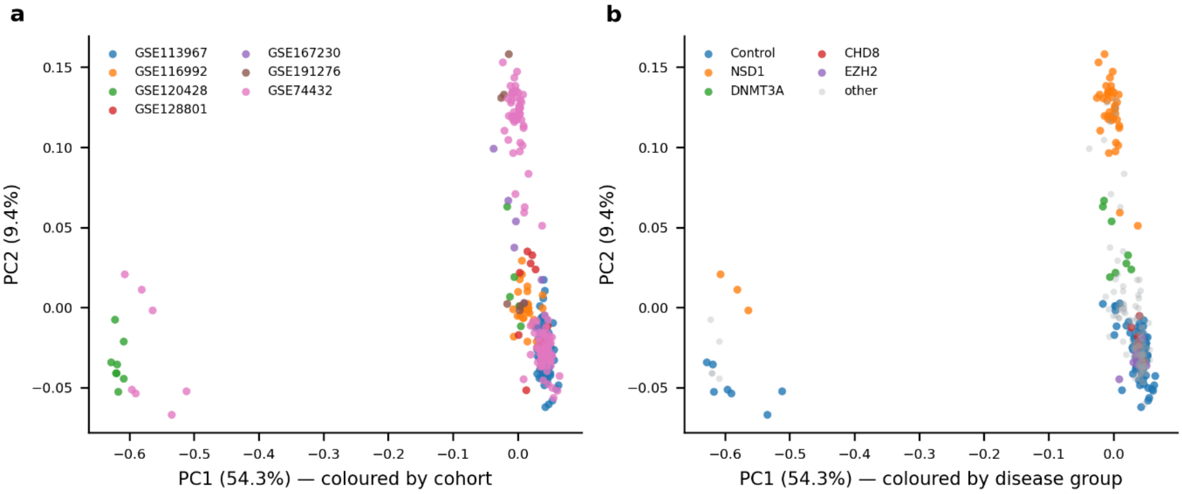


S3 Principal-component structure of the harmonised matrix, coloured by cohort and by group.

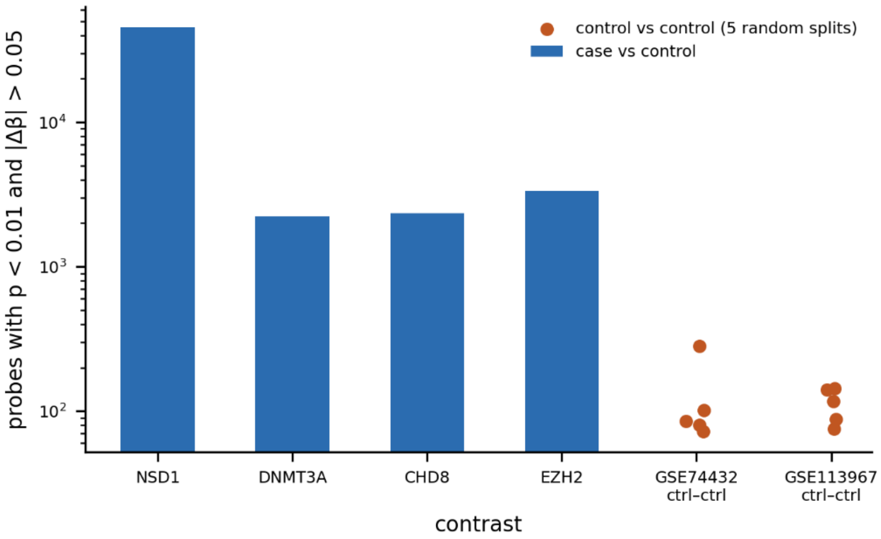


S4 Per-contrast technical floor from control-versus-control splits.

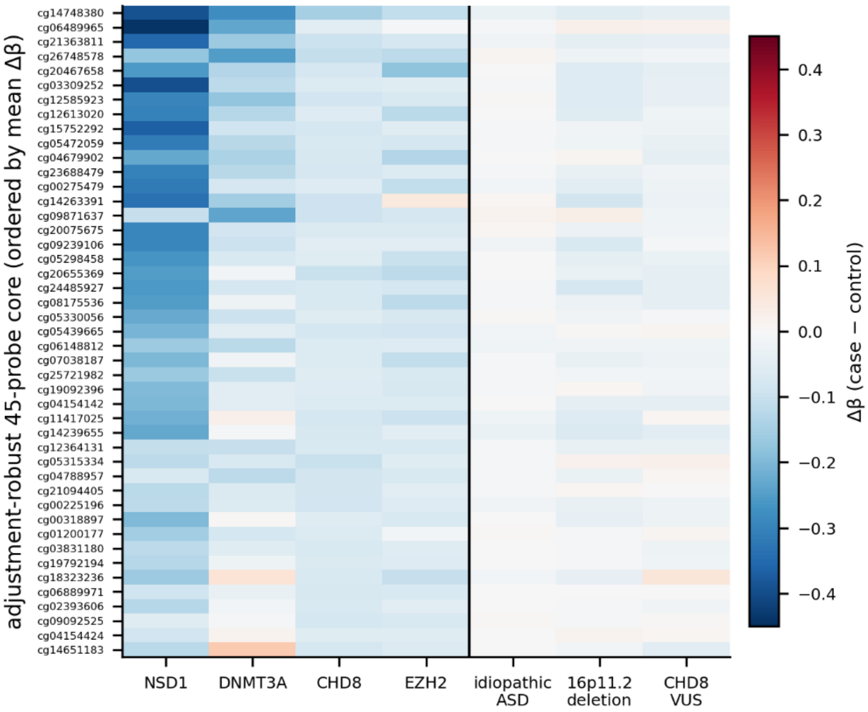


S5 Heatmap of the adjustment-robust 45-probe core.
